# A Unique Microglial State, Regulatory Microglia, in Human Brains and Brain Organoids in Alzheimer’s Disease

**DOI:** 10.64898/2026.11.30.770091

**Authors:** Jiyu Na, Jinhee Yoo, Rian Kang, Minjin Lee, Min-A Jeon, Byullee Park, Sang-Eun Lee, Jong-Chan Park

## Abstract

In Alzheimer’s disease (AD), microglia have diverse functional states in response to amyloid-beta (Aβ) pathology. However, unlike regulatory T cells in adaptive immunity, a regulatory microglial state remains undefined. Here, we identified an immunoregulatory microglial program characterized by a mature regulatory dendritic cell (mregDC)-like signature, which we termed regulatory microglia (MiReg). Trajectory analysis identified MiReg as a transcriptional branch associated with stage 1 disease-associated microglia (DAM1), distinct from DAM2. The proportion of MiReg cells increased following low-intensity pulsed ultrasound (LIPUS) stimulation in Aβ-exposed human induced pluripotent stem cell (iPSC)-derived microglia–cortical organoid co-cultures (iMG-iCOs). Human postmortem microglia from Aβ-positive cognitively normal (CN+) individuals, also known as preclinical AD, showed a stronger MiReg transcriptional signature than those from Aβ-positive individuals with Alzheimer’s disease dementia (ADD+). The MiReg signature was also reproduced in an independent dataset of iPSC-derived brain organoid–microglia assembloids (iBMAs) with *APOE3/E3* and *APOE4/E4* microglia. *MT-RNR2* was significantly upregulated in MiReg compared with chronic DAM2 (Chr-DAM2) and was identified as a key ligand in the ligand–receptor interactions. Together, our findings identify MiReg as a distinct immunoregulatory state of human microglia that may contribute to cognitive resilience in the face of Aβ pathology.

## 1. INTRODUCTION

Microglia are resident immune cells of the central nervous system (CNS). They help maintain brain homeostasis by clearing dead cells and protein aggregates and shape neural circuits by remodeling synapses^[1-3]^. In Alzheimer’s disease (AD), microglia contribute to amyloid-beta (Aβ) clearance, inflammatory mediator release, and synapse loss. Understanding the roles of microglia in AD therefore requires characterizing the immune responses associated with distinct microglial states. Traditionally, the M1/M2 framework has classified these responses as either pro-inflammatory (M1) or anti-inflammatory (M2)^[2, 4]^. Disease-associated microglia (DAM) have been associated with amyloid pathology, and the diversity of microglial responses in neurodegenerative diseases has been highlighted by the identification of DAM and related states^[5-7]^. However, this binary classification does not fully reflect the diversity of microglial states observed in AD^[4, 6-8]^. Because of the close association between microglial states and disease progression, numerous studies have sought to identify and characterize the microglial states that emerge under different disease conditions. For example, one single-cell RNA sequencing study identified transcriptional states associated with antigen presentation and cytokine responses in Aβ-responsive human microglia. Another study reported 12 distinct microglial transcriptional states in the brains of individuals with AD^[9, 10]^.

The diversity of microglial responses raises the question of whether microglia can themselves acquire functions that regulate local immune responses. In the immune system, specialized regulatory programs help prevent excessive inflammation and maintain tissue homeostasis^[11, 12]^. For example, FOXP3^+^ regulatory T cells (Tregs) maintain immune tolerance and suppress excessive immune responses^[12, 13]^. Dendritic cells (DCs) can also regulate immune responses. Although these immunoregulatory properties have been studied primarily in immature and semi-mature DCs, some mature DCs also express an immunoregulatory program ^[14, 15]^.

One example of this program is seen in mature regulatory dendritic cells (mregDCs). mregDCs represent a distinct cellular state characterized by the co-expression of maturation-associated genes, such as CD40 and CCR7, and immunoregulatory genes, including CD274, PDCD1LG2, and CD200^[15]^. This gene expression program has been observed in both conventional dendritic cell type 1 (cDC1) and type 2 (cDC2) populations and is conserved between mice and humans^[15].^ These findings suggest that immunoregulatory programs can emerge in mature immune cells and are not restricted to a specific cell lineage^[14]^.

Although specialized immunoregulatory programs have been identified in other immune cell types, whether human microglia can adopt a comparable state under disease conditions remains unclear. Previous studies have identified diverse microglial states in mouse models and human AD brains, including DAM and other activation-associated populations^[2, 5, 6, 16-20]^. However, these studies have primarily focused on inflammatory and disease-associated programs. Although *IL-10–STAT3* signaling has been described in microglia^[16, 21]^, its relationship to a distinct immunoregulatory state has not been established. The co-expression of maturation-associated and immunoregulatory genes in distinct DC subsets provides a rationale for investigating whether human microglia exhibit a similar immunoregulatory transcriptional program in response to Aβ.

Characterizing distinct microglial states provides a basis for their selective modulation. Several approaches have been explored to modulate microglial states, including cytokine treatment, receptor-targeted antibodies, and small-molecule inhibitors^[22, 23]^. Given the mechanosensitivity of microglia^[24]^, ultrasound has also emerged as a physical means of modulating microglial responses. In particular, low-intensity pulsed ultrasound (LIPUS) enables noninvasive stimulation with adjustable acoustic parameters. Previous studies have shown that LIPUS reduces the expression of pro-inflammatory mediators, including *TNF-α, IL-1β,* and *IL-6*, while increasing the expression of anti-inflammatory markers, such as *IL-10* and arginase-1, in murine microglial models^[24-32]^. These findings suggest that LIPUS may also modulate the relative abundance of microglial states associated with immune regulation.

To investigate these immunoregulatory responses in human microglia, we use human induced pluripotent stem cell (iPSC)-derived microglia (iMG). They exhibit key molecular and functional features of human microglia, such as phagocytosis and responses to inflammatory stimuli. iMG-based systems provide a model for direct investigation of human microglial responses and can help address limitations associated with interspecies differences in animal models and the limited physiological fidelity of established immortalized microglial cell lines^[9, 33]^. Co-culture with cortical organoids further enables microglial responses to be examined within a three-dimensional human neural environment. Therefore, in this study, this model was selected to investigate whether human microglia acquire an immunoregulatory transcriptional state in response to Aβ exposure.

In this study, we investigate whether human microglia adopt a distinct immunoregulatory transcriptional program in response to Aβ pathology using scRNA-seq of human iPSC-derived microglia–cortical organoid co-cultures (iMG-iCOs). We further determine the reproducibility of this program in an independent assembloid scRNA-seq dataset and its presence and association with cognitive status in single-nucleus RNA sequencing (snRNA-seq) data from Aβ-positive human postmortem cortex.

## 2. RESULTS

### 2.1 Experimental design

To investigate the heterogeneity of microglial responses to Aβ pathology, we performed scRNA-seq of iMG-iCOs **(Fig. 1a)**. Through transcriptomic profiling, we identified a previously uncharacterized microglial cluster indicating an mregDC-like immunoregulatory program. We further characterized this population based on its molecular signature, transcriptional trajectory, and ligand–receptor interactions. Given the previously reported modulatory effects of ultrasound on microglial responses, LIPUS was applied to modulate the newly identified microglial population^[24-32]^. Independent publicly available datasets of human iBMAs and human postmortem brains were further analyzed to assess the reproducibility and biological relevance of this population **(Fig. 1b)**. This experimental framework was designed to identify previously uncharacterized microglial programs associated with the regulation of immune responses to Aβ pathology.

**Figure 1.**
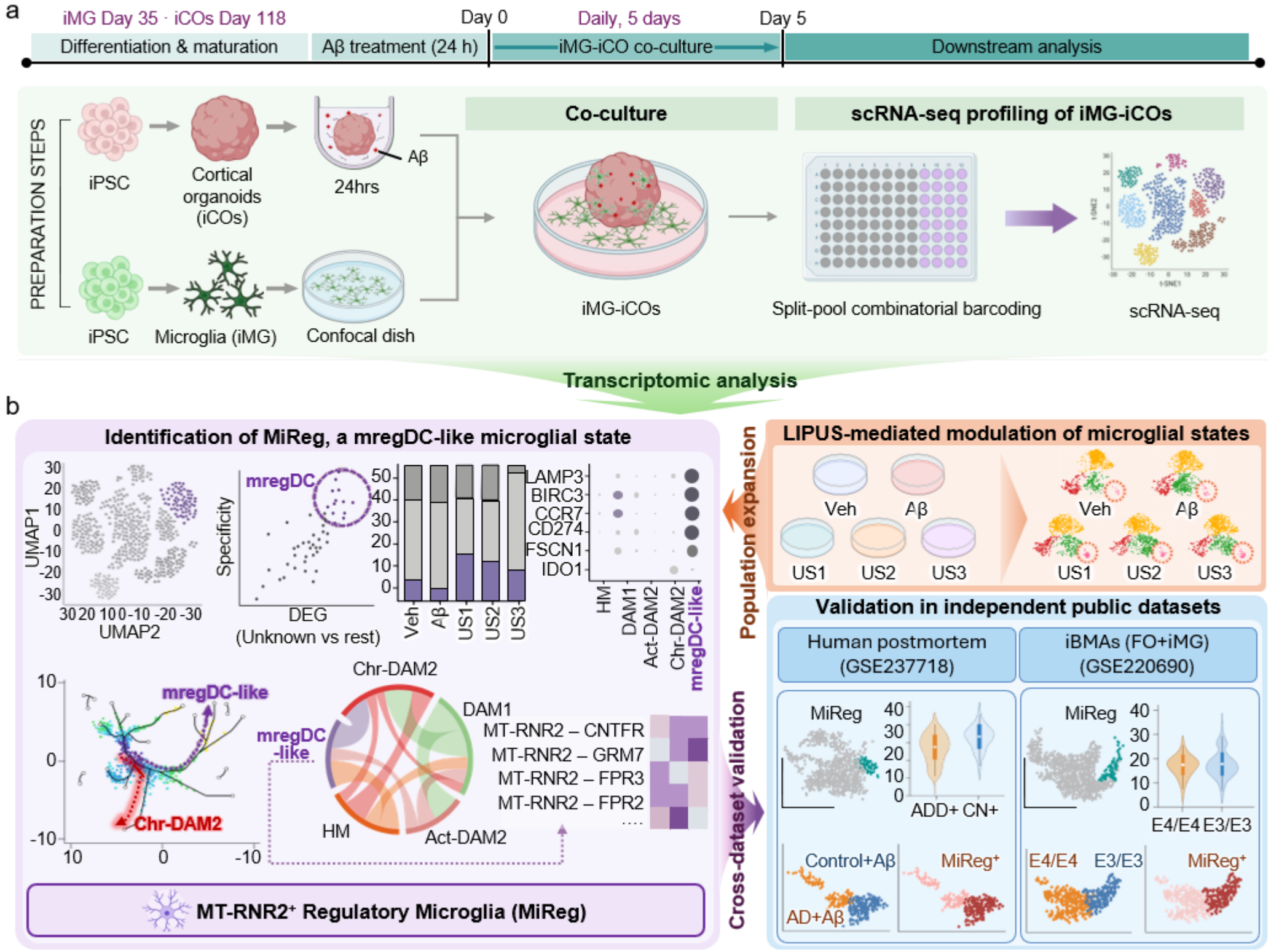
Experimental design and workflow of the identification and characterization of MiReg. **a.** Schematic of the microglia–cortical organoid co-culture models (iMG-iCOs) and single-cell RNA sequencing workflow. **b.** Overview of the workflow for identifying MiReg in iMG-iCOs, assessing the effect of LIPUS on the proportion of MiReg cells, and validating the MiReg signature in publicly available human postmortem brain and assembloid datasets.

### 2.2 Identification of a previously uncharacterized microglial state distinct from established microglial programs

Human iPSC-derived cortical organoids (iCOs; day 118) were treated with 2 μM Aβ for 24 h. The iCOs were then co-cultured with iMGs (day 35) to establish iMG-iCOs. After five days of co-culture, cells from two iMG-iCOs per experimental condition (Vehicle; Veh and Aβ) were pooled and subjected to scRNA-seq **(Fig. 2a)**. Unsupervised clustering of 5,266 cells identified nine transcriptionally distinct populations **(Fig. 2b)**. Eight clusters were annotated as known microglial states or neural cell populations—Homeostatic Microglia (HM), Stage 1 Disease-Associated Microglia (DAM1), Intermediate Disease-Associated Microglia Stage 2 (IM-DAM2), Activated Disease-Associated Microglia Stage 2 (Act-DAM2), Chronic Disease-Associated Microglia Stage 2 (Chr-DAM2), Proliferating/Radial Glia (RG), Mature/Pre-mature Astrocytes (P-AST), and Mature/Pre-mature Neurons (P-NN). However, one cluster could not be assigned to any established microglial identity and was designated Unknown **(Fig. 2b)**.

**Figure 2.**
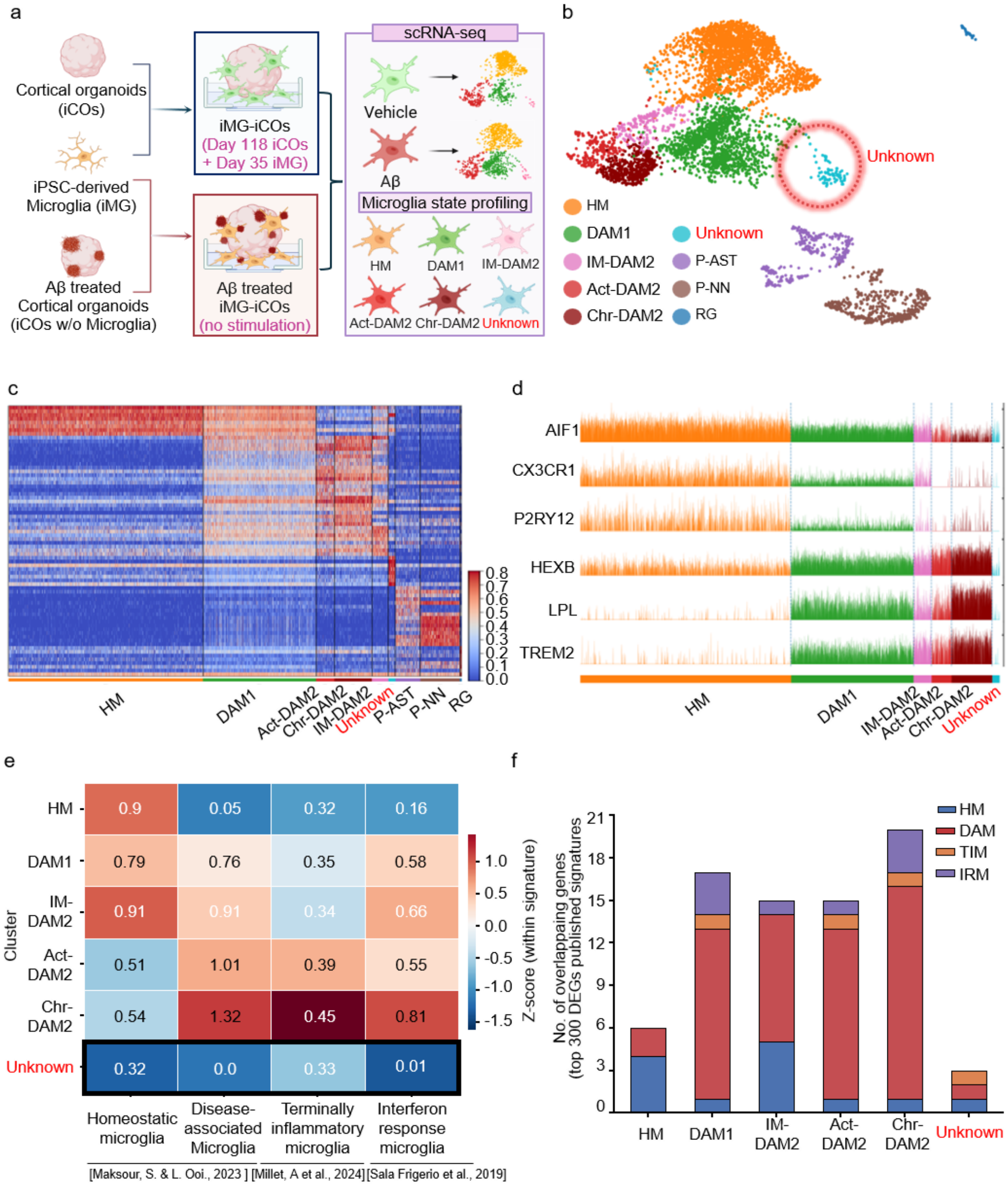
Identification of a previously unannotated microglial cluster in Aβ-stressed microglia–cortical organoid co-culture models (iMG-iCOs) **a.** Overall experimental design of this study. Human iPSC-derived cortical organoids (iCOs; day 118) were co-cultured with iPSC-derived microglia (iMGs; day 35) to generate microglia–cortical organoid co-culture models (iMG-iCOs). Aβ (2 μM, 24 h) was added to iCOs prior to microglial integration. scRNA-seq was performed on vehicle (Veh) and Aβ-treated iMG-iCOs. **b.** UMAP of profiled cells (n = 5,266) colored by cluster annotation: HM, DAM1, IM-DAM2, Act-DAM2, Chr-DAM2, P-AST, P-NN and RG. The circled cluster, which could not be assigned to any previously characterized microglial state, was labeled Unknown. **c.** Heatmap of the top 8 marker genes for each cluster. Color represents scaled expression (0–0.8 per gene). **d.** Tracks plot of canonical microglial genes (*AIF1, CX3CR1, P2RY12, HEXB, LPL, TREM2*). **e.** Heatmap of signature scores for published microglial states across clusters. The reference signatures include Homeostatic Microglia (HM) and Disease-associated Microglia (DAM) (Maksour, S. and L. Ooi, 2023^[33]^), Terminally Inflammatory Microglia (TIM) (Millet et al., 2024^[19]^), and Interferon Response Microglia (IRM) (Sala Frigerio et al., 2019^[34]^). Scores are shown as z-scores normalized within each signature. **f.** Stacked bar chart exhibits the number of genes shared between the top 300 DEGs of each cluster and each published signature: Homeostatic Microglia (HM) and Disease-associated Microglia (DAM) (Maksour, S. and L. Ooi, 2023^[33]^), Terminally Inflammatory Microglia (TIM) (Millet et al., 2024^[19]^), and Interferon Response Microglia (IRM) (Sala Frigerio et al., 2019^[34]^).

To determine whether the Unknown cluster exhibited microglial characteristics, we compared the expression patterns of the top eight marker genes from each cluster. The Unknown cluster exhibited a gene expression profile similar to those of the five annotated microglial populations (HM, DAM1, IM-DAM2, Act-DAM2, and Chr-DAM2), but distinct from those of astrocytes (P-AST), neurons (P-NN), and radial glia (RG) **(Fig. 2c).**

Consistent with this observation, the Unknown cluster retained the expression of microglial markers, including *AIF1, CX3CR1, P2RY12, HEXB,* and *TREM2* **(Fig. 2d)**. The expression of canonical microglial markers further supported the microglial identity of the Unknown cluster.

Whether the Unknown cluster corresponded to a known microglial state was then assessed. Each cluster was scored against published reference signatures for homeostatic and disease-associated microglia^[33]^, terminally inflammatory microglia (TIM)^[19]^, and interferon-response microglia (IRM)^[34]^. Whereas HM and IM-DAM2 exhibited relatively high homeostatic signature scores, Chr-DAM2 was predominantly associated with disease-associated, terminally inflammatory, and interferon-response signatures. In contrast, the Unknown cluster showed relatively limited enrichment for the four reference signatures **(Fig. 2e)**.

Comparison of the top 300 differentially expressed genes (DEGs) with the published signatures revealed only three overlapping genes in the Unknown cluster: *TMSB4X* (HM), *B2M* (DAM), and *MALAT1* (TIM) **(Fig. 2f)**. As the Unknown cluster showed limited correspondence with the reference signatures, we further analyzed its transcriptional profile. Among its top-ranked DEGs, we identified several genes associated with immune regulation, including *CD274, CCL22, LAMP3, BIRC3,* and *CCR7* **(Extended Data Fig. 1).**

Collectively, these findings identified a previously uncharacterized microglial population distinguished from established homeostatic, disease-associated, and inflammatory states by the preferential expression of immunoregulatory genes.

### 2.3 LIPUS increases the relative abundance of the uncharacterized microglial population

The Unknown cluster was detected in both Veh and Aβ-treated iMG-iCOs, accounting for 1.2% (22 of 1,898 microglia) and 2.3% (59 of 2,598 microglia) of the total microglial population, respectively **(Extended Data Fig. 2)**. The proportion of the Unknown cluster was approximately twofold higher in the Aβ-treated group than in the Veh group. However, the small number of cells limited further molecular characterization of this population.

Previous studies have reported that LIPUS modulates microglial inflammatory and anti-inflammatory responses^[24-32]^. Based on these findings, we applied LIPUS under three different conditions (US1, US2, and US3) to determine whether the proportion of the Unknown cluster could be increased.

Unsupervised clustering of 12,546 cells across the five experimental conditions (Veh, Aβ, US1, US2, and US3) identified nine clusters, including six microglial states **(Fig. 3a)**. The distribution of individual microglial states was subsequently examined across the five conditions **(Fig. 3b)**. The annotated microglial states exhibited distinct transcriptional profiles, including the expression of *CX3CR1* and *P2RY12* in homeostatic microglia, lysosomal and lipid metabolism-associated genes such as *APOE, CTSB,* and *CTSD* in DAM populations, and the preferential expression of *CD274, CCL22,* and *BIRC3* in the Unknown cluster **(Fig. 3c, d)**.

**Figure 3.**
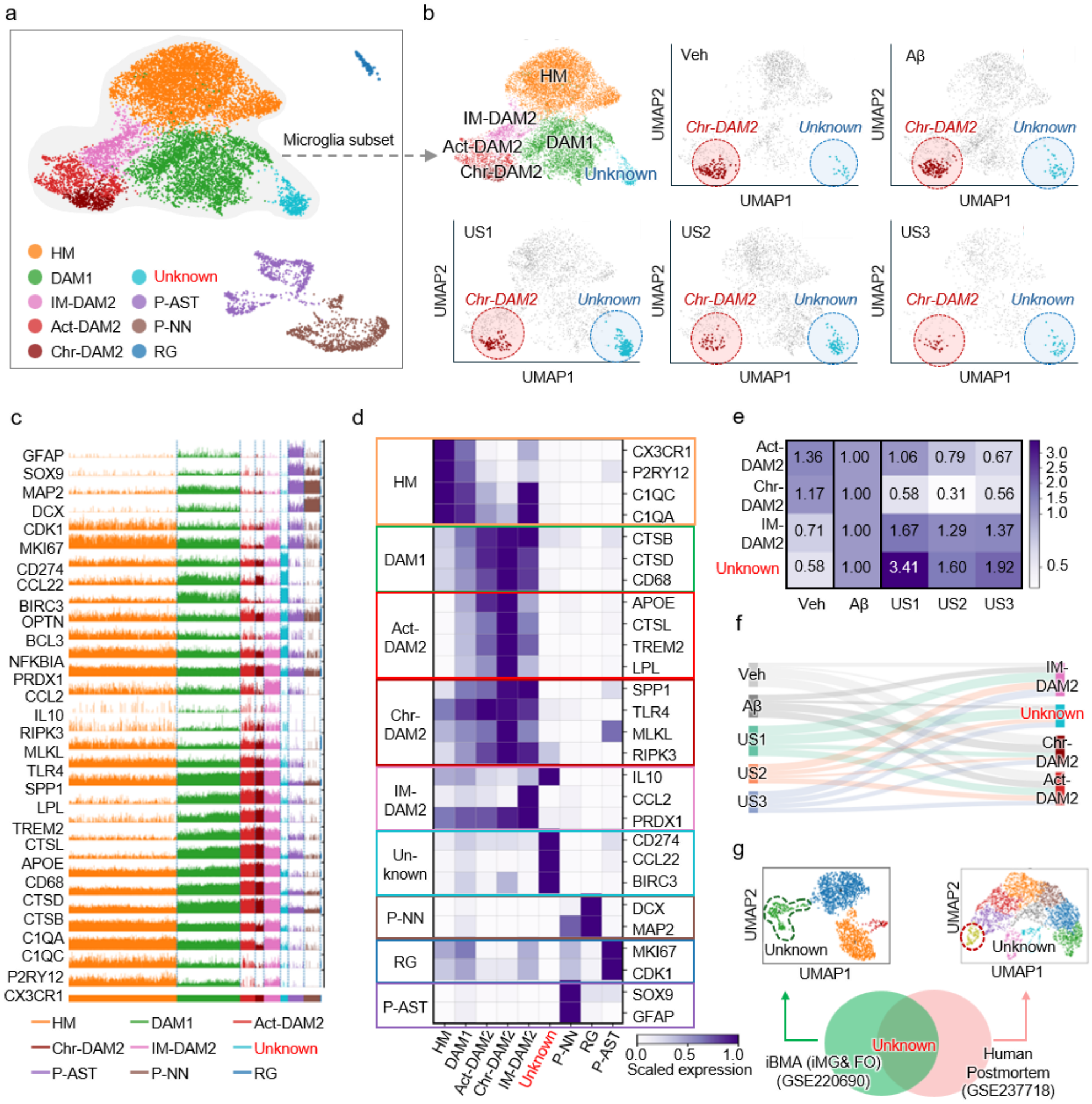
Expansion of the unannotated microglial cluster following LIPUS stimulation. **a.** UMAP of all cells across five conditions (n = 12,546) colored by cell type annotation. **b.** Microglia subset UMAP displayed separately for each condition (Veh, Aβ, US1, US2, US3), highlighting Chr-DAM2 (red) and Unknown (blue). **c.** Tracks plot of marker gene expression across clusters. **d.** Heatmap of cluster marker genes across cell types. Color denotes scaled expression (0–1 per gene). **e.** Proportions of selected microglial states among all microglia in each condition, shown as fold change relative to the Aβ condition. **f.** Relative proportions of IM-DAM2, Unknown, Act-DAM2 and Chr-DAM2 in each condition. **g**. Comparison of Unknown identified in iBMAs (forebrain organoid (FO)+iMG; JC Park et al., GSE220690) and in a human postmortem dataset (Li et al., GSE237718). UMAPs show Unknown localization in each dataset; the Venn diagram shows the overlap of Unknown marker genes.

Protein–protein interaction (PPI) network, Gene Ontology (GO), and pathway enrichment analyses revealed distinct functional programs across the annotated microglial states **(Extended Data Fig. 3**). HM was associated with complement signaling and synapse pruning, whereas DAM1 exhibited enrichment of Aβ clearance and lysosomal pathways. IM-DAM2 showed enrichment of *IL-10* signaling and regulation of cytokine production, while Act-DAM2 was associated with endocytosis and responses to Aβ. In contrast, Chr-DAM2 exhibited enrichment of lipid storage, cholesterol metabolism, and inflammatory responses. Together, these findings suggest that disease-associated microglial responses involve not only immune activation but also changes in Aβ processing, immune regulation, and lipid metabolism across the HM–DAM spectrum.

To assess the consistency of the initial findings, canonical microglial markers and published reference signatures were investigated in the combined dataset comprising all five conditions (Veh, Aβ, US1, US2, and US3) **(Extended Data Fig. 4a)**. As observed in the initial Veh and Aβ analysis, the Unknown cluster maintained microglial identity **(Extended Data Fig. 4b-d).** And the Unknown cluster showed minimal overlap with established microglial signatures, sharing only two of its top 300 DEGs: *SELPLG* (HM) and *CD74* (IRM) **(Extended Data Fig. 4e, f)**. Consistent with the initial analysis, the Unknown cluster retained its microglial identity and remained distinct from previously characterized microglial states in the combined dataset.

We next compared the proportions of microglial states across experimental conditions. Compared with the Aβ group, all three LIPUS-treated groups exhibited lower proportions of Chr-DAM2 and higher proportions of IM-DAM2 and the Unknown cluster **(Fig. 3b, e)**. The proportion of the Unknown cluster was 3.41, 1.60, and 1.92 times that of the Aβ group in US1, US2, and US3, respectively. The greatest increase was observed in US1, the condition with the lowest acoustic pressure **(Fig. 3e)**. These changes in microglial state composition were further visualized using Sankey diagrams **(Fig. 3f)**. Notably, the proportion of Chr-DAM2 decreased, whereas that of the Unknown cluster increased. These findings suggest that LIPUS can modulate the relative abundance of the Unknown cluster within the microglial response to Aβ pathology.

LIPUS treatment increased the proportion of the Unknown cluster. To determine whether this microglial state also exists without LIPUS stimulation, we analyzed independent publicly available datasets **(Fig. 3g)**. A distinct population expressing the Unknown signature was identified in human iPSC-derived microglia–brain organoid assembloids dataset (GSE220690). A similar signature was also detected in a human postmortem temporal cortex single-nucleus RNA sequencing (snRNA-seq) dataset (GSE237718). Together, these findings support the biological relevance of the transcriptional program identified in the Unknown cluster and suggest that Unknown is not an artificial cell state generated by LIPUS alone.

### 2.4 Identification of an mregDC-like immunoregulatory program in human microglia

To determine the molecular identity of the Unknown cluster, differential expression analysis was performed comparing the Unknown cluster against all other microglial clusters (one-vs-rest Wilcoxon rank-sum test; *adjusted P* < 0.001, log₂FC > 1.5). A total of 469 genes were significantly upregulated in the Unknown cluster. The 15 most specific marker genes of the Unknown cluster included three mregDC-associated genes: *LAMP3, CCR7,* and *BIRC3* **(Fig. 4a)**.

**Figure 4.**
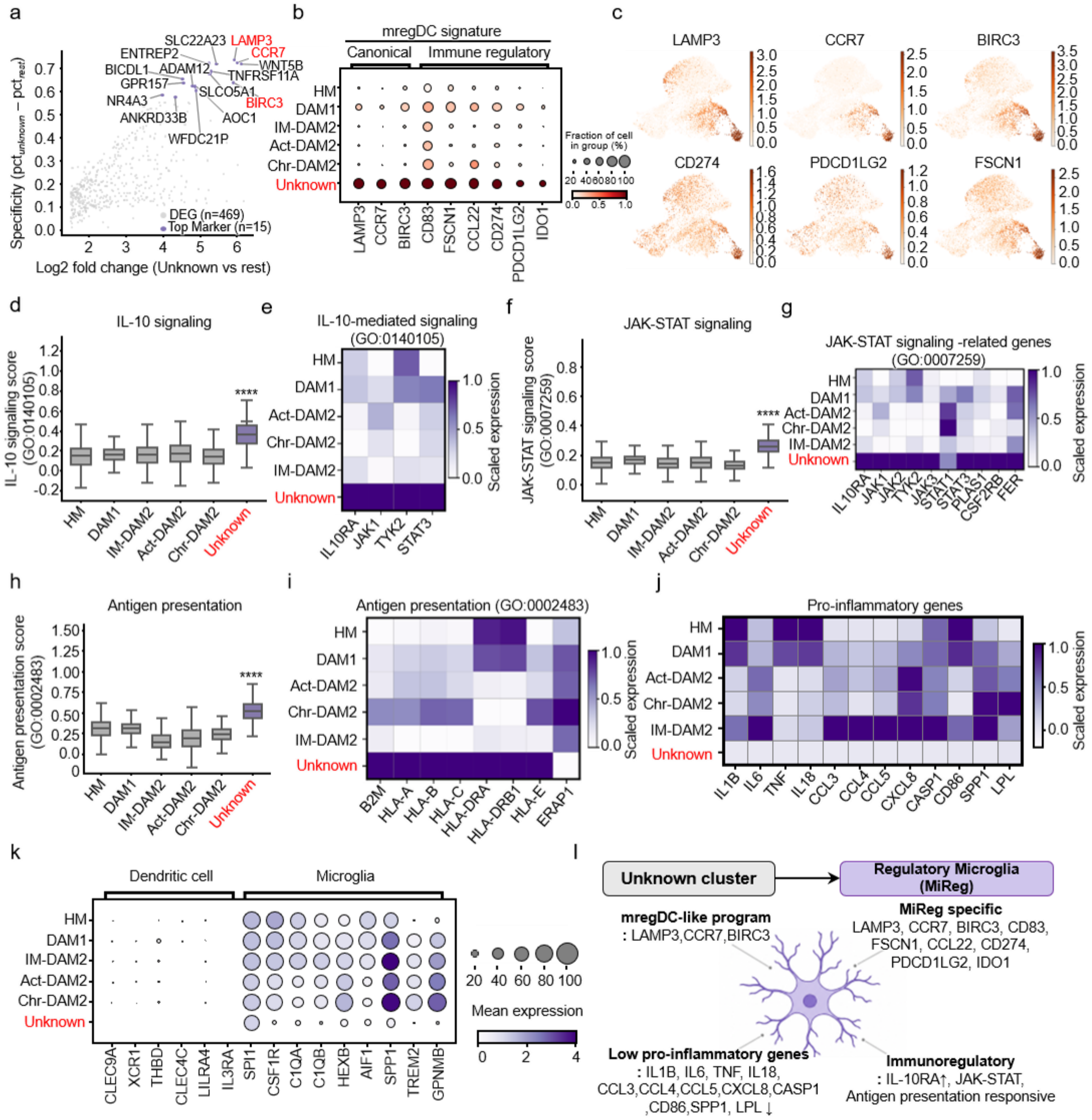
A previously unannotated cluster expresses an mregDC-like immunoregulatory program distinct from canonical microglial states. **a.** Marker genes defining the unannotated cluster, ranked by specificity (fraction of cluster cells expressing the gene minus fraction in all other cells) against log₂ fold change (one-vs-rest Wilcoxon rank-sum test; genes filtered at scores > 0, *adjusted P* < 0.001, log₂FC > 1.5; n = 469 genes). The top 15 specificity-ranked markers are represented in purple, including the mregDC-associated genes *LAMP3, CCR7* and *BIRC3* (red). **b.** Dot plot of canonical and immunoregulatory mregDC signature genes across microglial clusters. Dot size shows the fraction of expressing cells; color indicates scaled mean expression. **c.** UMAP feature plots showing the expression of selected mregDC-associated genes (*LAMP3, CCR7, BIRC3, CD274, PDCD1LG2,* and *FSCN1*) across the cell population. **d.** IL-10-mediated signaling score (GO:0140105) across clusters. **e.** Heatmap of IL-10 receptor cascade genes (*IL10RA, JAK1, TYK2, STAT3*). **f.** JAK–STAT signaling score (GO:0007259) across clusters. **g.** Representative JAK–STAT pathway genes from GO:0007259 are shown in a heatmap. **h.** Antigen processing and presentation score (GO:0002483) across clusters. **i.** Heatmap of antigen presentation genes from GO:0002483. **j.** Heatmap of pro-inflammatory genes; the unannotated cluster shows the lowest expression among all clusters. **k.** Expression of dendritic-cell markers (*CLEC9A, XCR1, THBD, CLEC4C, LILRA4, IL3RA*) and microglial markers (*SPI1, CSF1R, C1QA, C1QB, HEXB, AIF1, SPP1, TREM2, GPNMB*). **l.** Schematic summarizing the features of the unannotated cluster, designated regulatory microglia (MiReg). In **d**, **f** and **h**, statistical significance was assessed by comparing the Unknown cluster with each of the other microglial clusters individually using a one-sided Mann–Whitney U test, with Benjamini–Hochberg correction for the five comparisons; \*\*\*\**adjusted p* < 10⁻⁴ for all comparisons.

The mregDC program is characterized by the expression of both maturation-associated and immunoregulatory genes in conventional dendritic cells following antigen uptake^[14, 15]^. Based on the expression of *LAMP3, CCR7,* and *BIRC3*, we further examined whether the Unknown cluster exhibited an mregDC-like immunoregulatory program.

The Unknown cluster showed higher expression of mregDC-associated genes, including *LAMP3, CCR7, BIRC3, CD83,* and *FSCN1*, than the other microglial clusters. Immunoregulatory genes, including *CCL22, CD274 (PD-L1), PDCD1LG2 (PD-L2),* and *IDO1*, were also preferentially expressed in this cluster **(Fig. 4b)**. Furthermore, representative markers, including *LAMP3, CCR7, CD274, PDCD1LG2,* and *FSCN1*, were predominantly localized to the Unknown cluster in the UMAP plots **(Fig. 4c).** These findings indicate that the Unknown cluster exhibits an mregDC-like immunoregulatory transcriptional program.

Consistent with this identity, the Unknown cluster also showed enrichment of gene programs associated with immunoregulatory signaling. The *IL-10*-mediated signaling score (GO:0140105) was higher in the Unknown cluster than in any other microglial cluster (Mann–Whitney U test with Benjamini–Hochberg correction; *adjusted P* < 10⁻⁴ for all five comparisons; **Fig. 4d)**. Consistent with these results, key components of the IL-10 receptor signaling pathway, including *IL10RA, JAK1, TYK2,* and *STAT3*, were highly expressed in the Unknown cluster **(Fig. 4e)**. Notably, *IL10RA* was highly expressed, whereas *IL10* transcripts were not detected in this cluster. This expression pattern suggests that the Unknown cluster may respond to extracellular *IL-10*, although functional responsiveness was not directly established.

The JAK–STAT signaling score (GO:0007259) was also significantly higher in the Unknown cluster than in the other microglial clusters (Mann–Whitney U test with Benjamini–Hochberg correction; *adjusted P* < 10⁻⁴ for all five comparisons; **Fig. 4f)**. The Unknown cluster showed higher expression of *IL10RA, JAK1, TYK2, JAK3, STAT3, PIAS1, CSF2RB,* and *FER*. In contrast, *STAT1* expression was higher in Act-DAM2 and Chr-DAM2 **(Fig. 4g)**. *STAT3* is a key mediator of *IL-10* signaling^[16, 17, 21]^. The Unknown cluster preferentially expressed *IL-10–STAT3*-related genes, whereas *STAT1* expression was higher in Act-DAM2 and Chr-DAM2. These findings suggest that the Unknown cluster exhibits a distinct cytokine signaling program.

Antigen presentation-associated gene expression is another feature reported in mregDCs^[14, 15]^. We therefore examined antigen processing and presentation-related gene expression across microglial clusters. The Unknown cluster exhibited the highest antigen processing and presentation score (GO:0002483; Mann–Whitney U test with Benjamini–Hochberg correction; *adjusted P* < 10⁻⁴ for all five comparisons; **Fig. 4h)**. Consistent with this result, MHC class I-associated genes (*B2M, HLA-A, HLA-B, HLA-C,* and *HLA-E*) and MHC class II-associated genes (*HLA-DRA* and *HLA-DRB1*) were highly expressed in the Unknown cluster **(Fig. 4i)**. These findings suggest that antigen presentation is another molecular feature shared by the Unknown cluster and mregDCs.

Despite the high expression of antigen presentation-related genes, the Unknown cluster showed low expression of pro-inflammatory cytokines (*IL1B, IL6, TNF,* and *IL18*) and chemokines (*CCL3, CCL4, CCL5,* and *CXCL8*). The expression of inflammatory activation-related genes (*CASP1* and *CD86*) and DAM-associated genes (*SPP1* and *LPL*) was also low in this cluster **(Fig. 4j)**. These findings suggest that the Unknown cluster expresses antigen presentation and immunoregulatory programs without the high inflammatory gene expression observed in DAM2 populations.

Given the expression of mregDC-associated genes, we further examined whether the Unknown cluster retained its microglial identity. Microglial markers, including *CSF1R, C1QA, C1QB, HEXB, AIF1,* and *TREM2*, were expressed in the Unknown cluster. In contrast, cDC1 markers (*CLEC9A* and *XCR1*) and plasmacytoid dendritic cell markers (*CLEC4C* and *LILRA4*) showed low expression in this cluster **(Fig. 4k)**. The Unknown cluster also showed expression patterns of markers shared by microglia and macrophage (*PTPRC, CX3CR1, SPI1, and TYROBP*) and microglial markers (*P2RY12, CST3, TGFBR1, P2RY13, HEXB,* and *MEF2C*) similar to that of other microglial states. In contrast, markers of border-associated macrophage (BAM) (*LYVE1* and *F13A1*) and monocyte-derived macrophage (MdM) (*CCR2, FCN1,* and *S100A8*) showed minimal expression **(Extended Data Fig. 5)**. These findings support the microglial identity of the Unknown cluster despite its mregDC-like transcriptional profile. Based on its immunoregulatory features, including the mregDC-like signature, enrichment of genes associated with IL-10–STAT3 signaling and antigen presentation, and low expression of pro-inflammatory genes, we designated this population regulatory microglia (MiReg) **(Fig. 4l)**.

### 2.5 MiReg exhibits a distinct transcriptional trajectory and *MT-RNR2*-associated signaling program

To investigate the relationship between MiReg and other microglial states, pseudotime analysis was performed **(Fig. 5a, b)**. MiReg and the DAM2 states occupied distinct transcriptional branches associated with DAM1. This pattern was further supported by partition-based graph abstraction (PAGA), which showed a connection between MiReg and DAM1, while IM-DAM2, Act-DAM2, and Chr-DAM2 formed a separate branch **(Fig. 5c)**. These results suggest that MiReg may represent an alternative microglial response associated with DAM1, distinct from the DAM2 trajectory.

**Figure 5.**
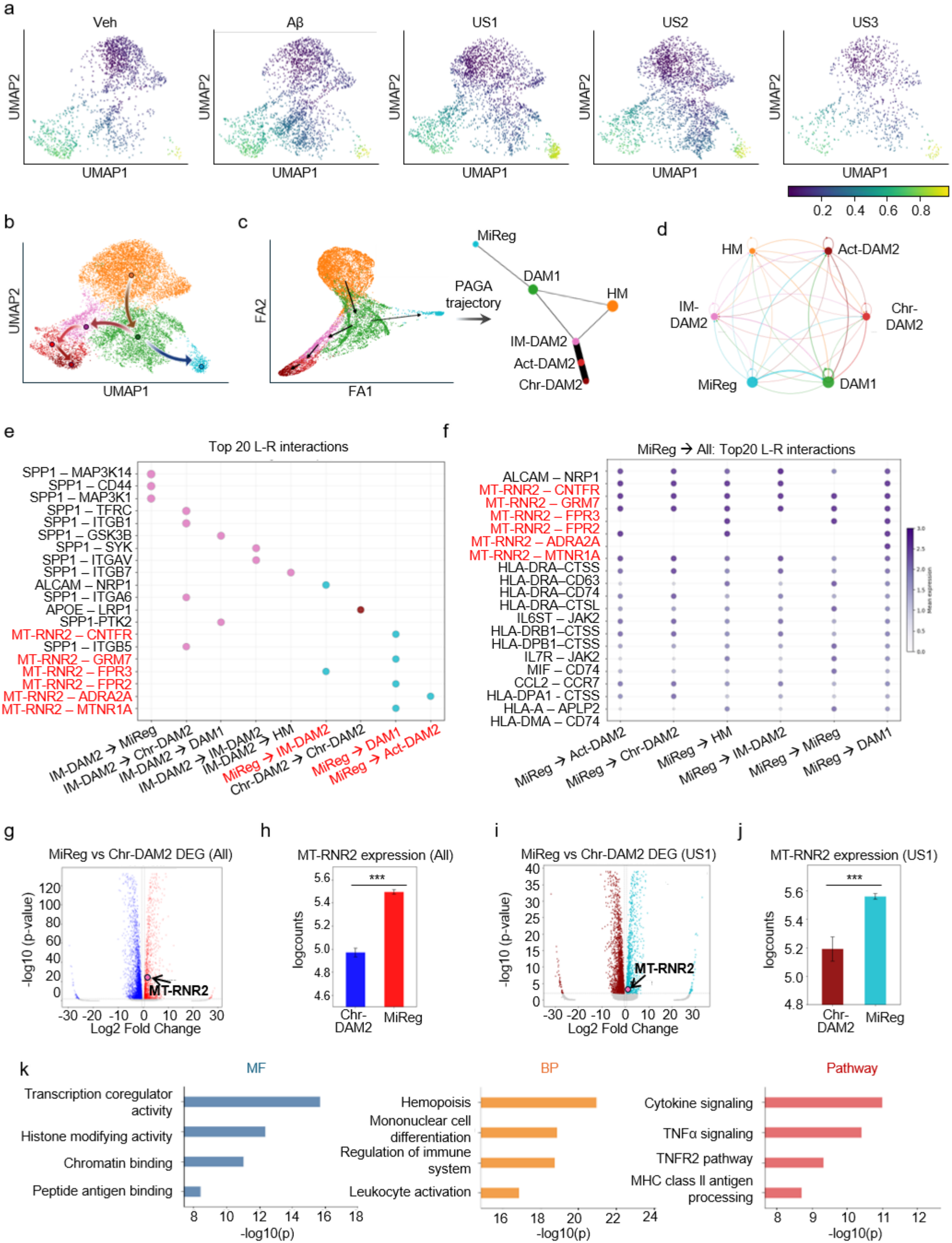
Distinct transcriptional trajectory and *MT-RNR2*-associated signaling features of MiReg. **a.** UMAPs of microglia, shown separately for each condition (Veh, Aβ, US1, US2, US3), colored by diffusion pseudotime (root: HM). **b.** Schematic of proposed transitions among microglial states based on pseudotime **(a)** and PAGA **(c)**, overlaid on the UMAP. **c.** Force-directed (FA) embedding and PAGA graph of microglial states. MiReg connects to DAM1, whereas DAM2 states (IM-, Act- and Chr-DAM2) form a separate branch. Edge width indicates connectivity. **d.** Circle plot of cell–cell communication among microglial states (CellChat/LIANA); edge width indicates the number of interactions. **e.** Top 20 ligand–receptor (L–R) interactions across sender and receiver state pairs. *MT-RNR2*-mediated interactions are highlighted in red. **f.** Top 20 L–R pairs with MiReg as the sender; color indicates mean expression /communication probability. Dot color indicates the microglial cluster. **g.** Volcano plot of DEGs between MiReg and Chr-DAM2 across all conditions; *MT-RNR2* is indicated. **h.** *MT-RNR2* expression level in Chr-DAM2 and MiReg across all conditions. **i.** Volcano plot with DEGs between MiReg and Chr-DAM2 in the US1 condition. **j.** *MT-RNR2* expression in Chr-DAM2 and MiReg in the US1 condition. **k.** Gene Ontology (MF, molecular function; BP, biological process) and pathway enrichment of MiReg up-regulated DEGs vs Chr-DAM2. In **g** and **i**, DEGs were identified by Wilcoxon rank-sum test. In **h** and **j**, bars show mean *± s.e.m*. of log-normalized counts; two-sided Wilcoxon rank-sum test; \*\*\**p* < 0.001.

We next examined ligand–receptor interactions to investigate differences in intercellular communication among microglial states. The highest number of interactions was observed between MiReg and DAM1 **(Fig. 5d)**. Among the top 20 ligand–receptor pairs, *SPP1*- and *APOE*-associated interactions, including *SPP1–CD44, SPP1–ITGB1,* and *APOE–LRP1*, were prominent in DAM populations. In contrast, *MT-RNR2*-associated interactions, including *MT-RNR2–CNTFR, MT-RNR2–FPR3, MT-RNR2–FPR2,* and *MT-RNR2–GRM7*, were prominent in interactions originating from MiReg **(Fig. 5e)**.

When MiReg was selected as the sender population, *MT-RNR2*-associated interactions remained among the top 20 ligand–receptor pairs. Antigen presentation-related interactions, including *HLA-DRA–CD74, HLA-DMA–CD74*, and *HLA-DRA–CTSS*, were also identified **(Fig. 5f)**. These findings suggest that MiReg exhibits a distinct intercellular communication profile characterized by *MT-RNR2*-associated interactions rather than the *SPP1*- and *APOE*-associated interactions prominent in DAM populations.

*MT-RNR2* contains the coding sequence for humanin, a mitochondria-derived peptide with reported cytoprotective and neuroprotective effects^[18, 35]^. Since *MT-RNR2*-associated interactions were prominent in MiReg, *MT-RNR2* expression was compared between MiReg and Chr-DAM2. Across all experimental conditions, *MT-RNR2* expression was significantly higher in MiReg than in Chr-DAM2 (two-sided Wilcoxon rank-sum test; *P* < 0.001; **Fig. 5g, h**). A similar difference was observed in the US1 group, which showed the greatest increase in the proportion of MiReg following LIPUS treatment (*P* < 0.001; **Fig. 5i, j**). The higher expression of MT-RNR2 in MiReg within the same experimental condition further supports its association with the molecular characteristics of MiReg.

To identify additional molecular differences between MiReg and Chr-DAM2, GO and pathway enrichment analyses were performed using genes upregulated in MiReg. Several immune-related pathways were enriched in MiReg, including *TNFR2* signaling, *TNF*α signaling, cytokine signaling, and MHC class II antigen processing. Biological processes related to immune system regulation, mononuclear cell differentiation, and leukocyte activation were also enriched. In addition, molecular functions related to peptide antigen binding, chromatin binding, transcription coregulator activity, and histone-modifying activity were enriched in MiReg **(Fig. 5k)**.

Among these pathways, TNFR2 signaling was of particular interest because of its previously reported anti-inflammatory and neuroprotective effects in microglia^[36, 37]^. Furthermore, BIRC3, one of the most specific marker genes of MiReg, encodes cIAP2, which participates in TRAF2-associated TNF receptor signaling^[38]^. The enrichment of TNFR2 signaling and high expression of BIRC3 suggest that TNFR2-related pathways may contribute to the immunoregulatory characteristics of MiReg.

The enrichment of MHC class II antigen processing and peptide antigen binding was consistent with the high expression of antigen presentation-related genes observed in MiReg **(Fig. 4h, i)**. Chromatin binding, transcription coregulator activity, and histone-modifying activity were also enriched, suggesting additional differences in transcriptional regulation between MiReg and Chr-DAM2.

Together, these findings suggest that MiReg represents a distinct immunoregulatory microglial state in response to Aβ pathology, with a transcriptional trajectory and molecular features distinct from those of Chr-DAM2.

### 2.6 Cross-dataset validation of the MiReg state in iPSC-derived and human postmortem brain microglia

To determine whether MiReg could be identified in independent datasets, two publicly available human datasets were analyzed: iPSC-derived microglia–brain organoid assembloids dataset (GSE220690) and a postmortem temporal cortex dataset (GSE237718) **(Fig. 6)**.

**Figure 6.**
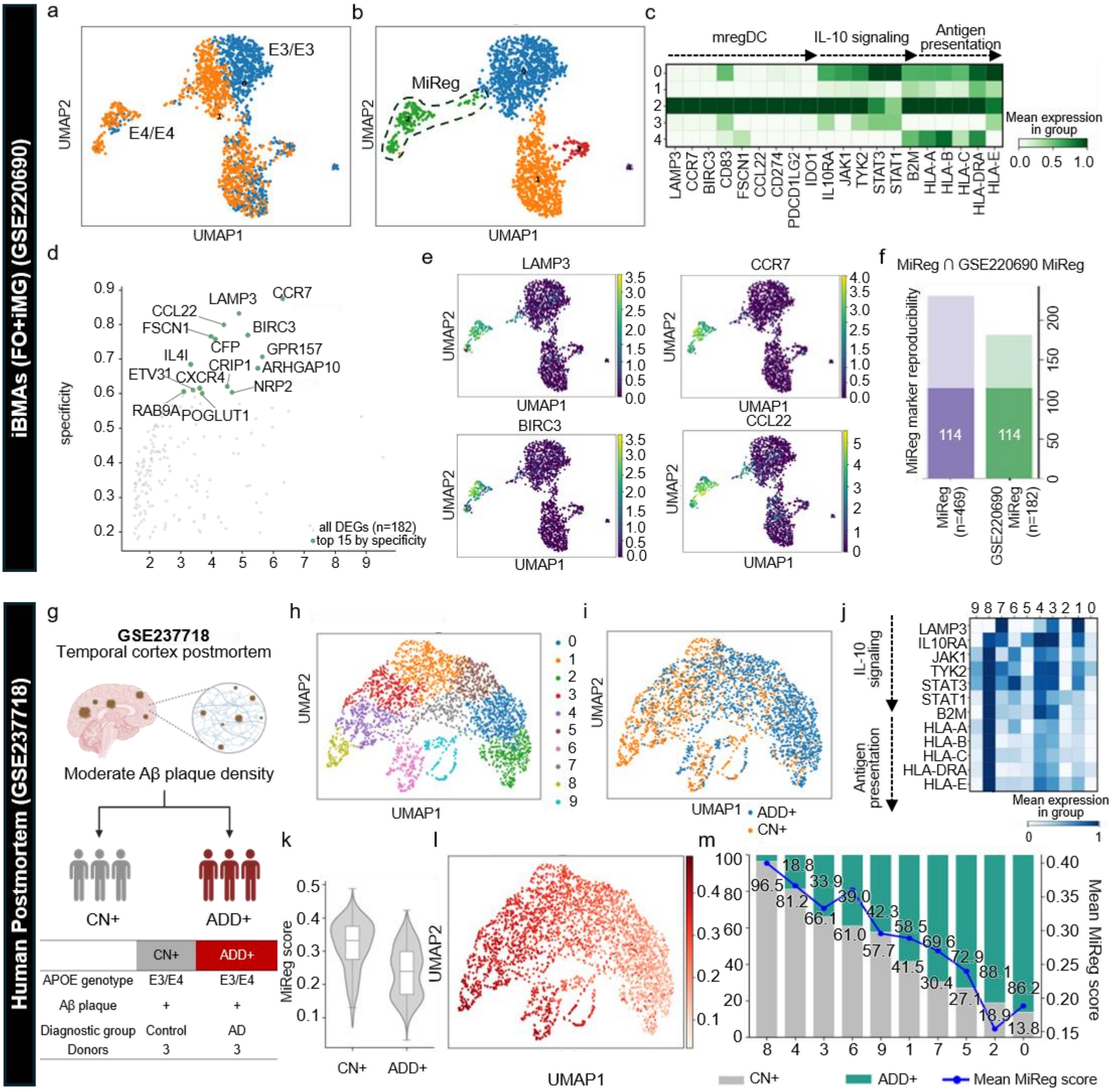
Cross-dataset validation of the MiReg state in iPSC-derived and human postmortem microglia. **a.** UMAP of the microglia subset from an independent iBMAs dataset (FO + iMG; GSE220690), colored by *APOE* genotype (*E3/E3* vs *E4/E4*). **b.** UMAP of the microglia subset colored by cluster, with the MiReg cluster outlined. **c.** Expression of genes used to annotate the MiReg cluster, grouped as mregDC, IL-10 signaling and antigen presentation genes, across microglial clusters 0–4; MiReg corresponds to cluster 2. Color indicates per-gene scaled mean expression. **d.** MiReg marker genes expressed in GSE220690. Differentially expressed genes of the MiReg cluster versus all other microglial clusters (one-vs-rest Wilcoxon rank-sum test; score > 0, *adjusted P* < 0.001, log₂FC > 1.5; n = 182) are plotted as specificity (fraction of expressing cells in MiReg minus that in other clusters) against log₂ fold change. The top 15 specificity-ranked marker genes are labeled. **e.** UMAP of the MiReg marker genes *LAMP3, CCR7, BIRC3* and *CCL22.* **f.** Overlap of MiReg DEGs between this study (n = 469) and GSE220690 (n = 182). **g.** Schematic of dataset composition from the human postmortem temporal cortex dataset (GSE237718). **h.i.** UMAP of microglia cell type cluster of human postmortem temporal cortex data, colored by cluster **(h)** and condition **(i)**. **j.** Expression level of IL-10 signaling and antigen presentation–related gene expression across microglia subclusters. **k.** MiReg score distributions by CN+ and ADD+. **l.** UMAP exhibits MiReg score. **m.** Cell proportions and mean MiReg scores through each cluster.

In GSE220690, *APOE3/E3*- or *APOE4/E4*-derived microglia were co-cultured with *APOE3/E3* cortical organoids and profiled by scRNA-seq. Microglial cells were independently clustered **(Fig. 6a)**, and a distinct cluster with a MiReg-like transcriptional signature was identified **(Fig. 6b)**. We confirmed that the population of microglia assigned to the MiReg-like cluster tended to be higher in the *APOE4/E4* group than in the *APOE3/E3* group. This cluster showed increased expression of mregDC-associated genes, as well as genes related to *IL-10* signaling and antigen presentation **(Fig. 6c)**. The identified cluster exhibited the immunoregulatory profile of MiReg in the iMG–iCOs scRNA-seq dataset, supporting the identification of a MiReg-like state in an independent human assembloid model. And the higher proportion of MiReg-like microglia in the *APOE4/E4* group may reflect a compensatory immunoregulatory response to early AD-related changes.

Differential expression analysis identified 182 upregulated genes in the MiReg-like cluster (one-vs-rest Wilcoxon rank-sum test; *adjusted P* < 0.001, log₂FC > 1.5). Among the most specific marker genes were LAMP3, CCR7, and BIRC3 **(Fig. 6d)**. UMAP feature plots also showed that *LAMP3, CCR7, BIRC3,* and *CCL22* were predominantly expressed in this cluster **(Fig. 6e)**. Together, these results indicate that both the characteristic markers and the broader transcriptional profile of MiReg were also detected in an independent assembloid dataset.

To further assess transcriptional similarity, DEGs from MiReg in our iMG–iCOs dataset (n = 469) and the MiReg-like cluster in GSE220690 (n = 182) were compared. A total of 114 DEGs were shared between the two populations, accounting for 62.6% of the DEGs identified in GSE220690 **(Fig. 6f)**. This overlap further supports the transcriptional similarity between the two populations.

To assess whether MiReg characteristics differ by cognitive status in the presence of Aβ pathology, publicly available human postmortem transcriptomic data were used (GSE237718). Three Aβ-positive cognitively normal (CN+) individuals, also known as preclinical AD, and three Aβ-positive individuals with Alzheimer’s disease dementia (ADD+) were selected, all with Aβ plaque and the *APOE3/E4* genotype **(Fig. 6g)**. MiReg scores and associated gene expression patterns were analyzed in microglial clusters from individuals within the same categories of Aβ pathology and genotype. Ten clusters were identified by microglial subclustering, and cell distributions were visualized by cluster and condition using UMAP **(Fig. 6h, i)**.

The MiReg score was calculated from genes upregulated in MiReg under the US1 condition compared with Chr-DAM2 to quantify the MiReg-associated transcriptional signature in individual microglia and assess its presence in human postmortem tissue. Genes associated with *IL-10* signaling and antigen presentation were most highly expressed in cluster 8, identifying a microglial population in which these features co-occurred **(Fig. 6j)**. Cell-level MiReg scores tended to be higher in the CN+ group than in the ADD+ group **(Fig. 6k)**. On the UMAP, microglial clusters with a higher proportion of CN+ cells tended to show higher MiReg scores **(Fig. 6l)**. These findings support the presence of a MiReg-like microglial population in human postmortem brain tissue. Cluster 8 exhibited both MiReg-associated and immunoregulatory transcriptional features. Comparison of mean MiReg scores across clusters showed the highest score in microglial cluster 8 and the lowest in cluster 0 **(Fig. 6m)**. CN+ group cells accounted for 96.5% of microglial cluster 8, whereas CN+ cells accounted for 13.8% of microglial cluster 0. Across clusters, higher mean MiReg scores tended to coincide with a higher proportion of CN+ microglia.

These findings suggest that the microglial immunoregulatory response reflected in a stronger MiReg transcriptional signature may contribute to the preservation of cognitive function in individuals with comparable Aβ plaque density and the same *APOE* genotype. Together with the findings in Aβ-exposed and *APOE4/E4* microglia, this pattern suggests that a MiReg-associated immunoregulatory response may be more prominent during an early response to Aβ pathology and may help preserve cognitive function despite Aβ pathology.

## 3. DISCUSSION

Microglial responses to Aβ in AD have largely been studied in the context of inflammatory activation and DAM. However, how microglia regulate their immune responses under Aβ pathology remains unclear. Using iMG-iCOs, we identified a previously uncharacterized microglial state with an immunoregulatory transcriptional program, which we termed MiReg. Our findings suggest that microglia may respond to Aβ pathology not only through inflammatory activation but also through compensatory immune regulation.

An important feature of MiReg is its transcriptional similarity to mregDC. In dendritic cells, the mregDC program develops in both cDC1 and cDC2 populations following tumor-antigen uptake^[14, 15]^. This program includes genes involved in maturation, antigen presentation, and immune regulation. Similarly, MiReg exhibited high expression of immunoregulatory genes, including CD274, PDCD1LG2, and IDO1, together with antigen presentation-related genes. In contrast, the expression of pro-inflammatory genes, including IL1B, IL6, and TNF, was relatively low. These features suggest that MiReg may participate in immune regulation without promoting excessive inflammatory responses. The transcriptional similarity between MiReg and mregDCs also suggests that different myeloid cell types may adopt similar regulatory programs while maintaining their cellular identities. Such transcriptional diversity highlights the limitations of the traditional M1/M2 classification in describing microglial responses^[4, 7]^.

In AD, controlling excessive inflammation without compromising Aβ clearance is particularly important. Previous studies in APP mouse models showed that increased *IL-10* expression worsened Aβ accumulation and cognitive impairment, whereas *IL-10* deficiency reduced AD-related pathology^[16, 21]^. MiReg showed high *IL10RA* expression, whereas *IL10* transcripts were not detected. This expression pattern suggests that MiReg may respond to extracellular *IL-10* and participate in the regulation of local inflammatory responses. *TNFR2*-related signaling was also enriched in MiReg. Previous studies have shown that *TNFR2* signaling promotes anti-inflammatory gene expression in microglia and reduces neuroinflammation^[36, 37]^. MiReg also expressed *BIRC3*, which encodes cIAP2, a protein involved in TNF receptor signaling^[38]^. These findings suggest that *TNFR2*-related signaling may contribute to the immunoregulatory features of MiReg. Further studies are needed to understand how these immunoregulatory programs affect inflammation and Aβ clearance in MiReg.

Previous studies have described the progression of microglia from a homeostatic state through DAM1 to DAM2 in response to Aβ pathology^[5-8]^. However, our trajectory analysis showed that MiReg and chronic DAM2 (Chr-DAM2) formed separate branches connected to DAM1. While Chr-DAM2 showed transcriptional features related to chronic inflammation, MiReg exhibited an immunoregulatory transcriptional program. These findings suggest that microglia exposed to Aβ may follow an alternative pathway toward an immunoregulatory state rather than progressing toward chronic inflammation. This alternative pathway may reflect a compensatory response to Aβ pathology.

Another notable feature of MiReg was its high expression of *MT-RNR2*. *MT-RNR2* contains the coding sequence for humanin, a mitochondria-derived peptide with reported cytoprotective and neuroprotective effects^[18, 35]^. Humanin has also been reported to promote the resolution of inflammation in human macrophages^[39]^. Based on these findings, high *MT-RNR2* expression in MiReg may reflect a cellular response to Aβ-induced stress and may be related to immune regulation. Our cell–cell interaction analysis also *MT-RNR2*-associated interactions between MiReg and surrounding cells. However, further studies are needed to confirm humanin production in MiReg and its role in microglial immune regulation.

Microglia can play a protective role during the early stages of AD. Previous studies have shown that microglia form a barrier around Aβ plaques, limiting the spread of Aβ and reducing damage to surrounding neurites^[40]^. Studies of human brain tissues have also identified cellular responses specific to early Aβ pathology^[41]^. In our study, the proportion of MiReg increased following Aβ exposure. In addition, a higher population of MiReg-like microglia was observed in the *APOE4/E4* group in an independent iPSC-derived assembloid dataset (GSE220690). These findings suggest that MiReg may develop as a compensatory immune response to AD-related pathological stress.

Our analysis of human postmortem brain tissue also suggested a potential protective role for MiReg. CN+ individuals showed a stronger MiReg transcriptional signature than ADD+ individuals, despite comparable Aβ plaque density and the same *APOE3/E4* genotype. Previous studies have reported differences in microglial responses between individuals with dementia and those who maintain cognitive function despite AD pathology^[42, 43]^. These observations suggest that the regulation of microglial immune responses may be important for maintaining cognitive function in the presence of Aβ pathology. MiReg may represent a microglial state associated with this protective response.

Together, our findings in Aβ-exposed iMG-iCOs, *APOE4/E4* microglia, and human postmortem brain tissue suggest that MiReg may represent a compensatory immunoregulatory state during the early stages of AD. MiReg may help control excessive inflammation and reduce neuronal damage. Maintaining this microglial state may therefore contribute to the preservation of cognitive function despite Aβ pathology. Conversely, reduced MiReg-associated immune regulation may contribute to excessive inflammation and neuronal damage in AD. Further studies are needed to determine whether MiReg directly protects neurons and contributes to the preservation of cognitive function.

The increased proportion of MiReg following LIPUS treatment suggests that this microglial state can be modulated non-invasively. If MiReg has protective functions, increasing its proportion may help regulate excessive neuroinflammation in AD. Targeting specific immunoregulatory microglial states, rather than broadly suppressing microglial activation, may provide a new strategy for maintaining brain homeostasis.

Several limitations should be considered. First, the immunoregulatory features of MiReg were identified primarily through transcriptomic analyses. Further studies are needed to validate its molecular characteristics at the protein level and determine whether MiReg directly regulates inflammatory responses, Aβ clearance, and neuronal survival. Second, *MT-RNR2*-associated cell–cell interactions were predicted computationally. Further experiments are required to confirm humanin production and its potential protective effects. Finally, trajectory analysis predicts possible changes between microglial states but does not directly demonstrate cell state transitions.

## 4. CONCLUSION

In this study, we identified MiReg, a distinct microglial state characterized by an mregDC-like immunoregulatory program and elevated *MT-RNR2* expression. These molecular features suggest that MiReg may contribute to the regulation of inflammatory responses to Aβ pathology. The stronger MiReg transcriptional signature in CN+ than in ADD+ suggests a potential association between MiReg and preserved cognitive function despite Aβ pathology. Collectively, our findings provide new insights into microglial immunoregulatory responses and their potential protective role in AD.

## METHODS

### Human induced pluripotent stem cells (iPSCs)

iPSCs were detached using ReLeSR (ST100-0483, STEMCELL Technologies) and seeded onto cell culture dishes (20100, SPL) coated with Matrigel hESC-qualified Matrix (354277, Corning). Cells were maintained in mTeSR Plus medium (ST100-0276, STEMCELL Technologies) at 37 °C in 5% CO₂, with daily medium changes.

### Generation of cortical organoids

iPSCs were detached with ReLeSR (STEMCELL Technologies, cat. no. ST100-0483), and 1 × 10⁶ cells per well were seeded into AggreWell 800 24-well plates (STEMCELL Technologies, cat. no. ST34815). To induce embryoid body (EB) formation, cells were cultured in EB formation medium (STEMCELL Technologies, cat. no. 05893) supplemented with the ROCK inhibitor Y-27632 (Abcam, cat. no. ab144494). The next day, the medium was replaced with EB formation medium without Y-27632. From day 2 to day 5, the medium was changed every other day to DMEM/F-12 supplemented with GlutaMAX (Gibco, cat. no. 10565-018), KnockOut Serum Replacement (Gibco, cat. no. 10828010), 1% MEM Non-Essential Amino Acids (Gibco, cat. no. 11140050), 0.1 mM 2-mercaptoethanol (Gibco, cat. no. 21985023), penicillin-streptomycin (100 U/mL penicillin and 100 µg/mL streptomycin, Sigma, cat. no. P4333), 10 µM dorsomorphin (Sigma, cat. no. P5499), and 10 µM SB-431542 (Tocris Bioscience, cat. no. 1614). On day 6, the EBs were collected into a 100-mm petri dish and individually transferred to ultra-low attachment 96-well plates (Corning, cat. no. 7007) on day 7. The organoids were subsequently maintained in Neurobasal-A medium (Gibco, cat. no. 10888-022) supplemented with B-27 supplement minus vitamin A (Gibco, cat. no. 12587010), GlutaMAX (Gibco, cat. no. 35050-061), penicillin-streptomycin, and 0.5% (v/v) Matrigel (Corning, cat. no. 354234). During the early expansion stage, 20 EGF (PeproTech, cat. no. AF-100-15-500ug) and 20 ng/mL bFGF (PeproTech, cat. no. 100-18B) were added to the medium. The medium was changed daily from day 6 to day 16 and every other day from day 17 to day 24. From day 25 to day 42, 20 ng/ml BDNF (PeproTech, cat. no. 450-02) and 20 ng/mL NT-3 (PeproTech, cat. no. 450-03) were added to the medium. The medium was changed every other day during this period. From day 43 onward, the organoids were transferred into ultra-low attachment flat-bottom 24-well plates (Corning, cat. no. 3473) and cultured in Neurobasal-A medium supplemented with B-27 supplement minus vitamin A (Gibco, cat. no. 12587010), GlutaMAX (Gibco, cat. no. 35050-061), penicillin-streptomycin. The culture medium was refreshed every 4 days through day 118.

### Generation of iPSC-derived microglia (iMG)

Hematopoietic progenitor cells (HPCs) were initially generated from iPSCs with the STEMdiff Hematopoietic Kit (STEMCELL Technologies, cat. no. 05310), following the manufacturer’s protocol. On day -1, iPSCs were cultured with mTeSR Plus medium (STEMCELL Technologies, cat. no. ST100-0276) on Matrigel ESC-qualified Matrix (Corning, cat. no. 354277) coated 12-well cell culture plates (SPL, cat. no. 30012). On day 0, once 20-40 surviving colonies were observed, the medium was switched to Hematopoietic kit Medium A to induce mesoderm. And half of the medium was replaced on day 2. On day 3, Hematopoietic kit Medium A was replaced with Hematopoietic kit Medium B, and half-medium changes were performed on days 5, 7, and 10. On day 12, HPCs were collected and resuspended in 2 mL of iMG differentiation medium containing a cocktail of three cytokines, 100 ng/mL IL-34 (PeproTech, cat. no. 200-34), 50 ng/mL TGF-β1 (PeproTech, cat. no. 100-21), and 25 ng/mL GM-CSF (PeproTech, cat. no. 300-03). GM-CSF was included to induce a diverse range of microglial subtypes and functional activities^[44]^. The cells were seeded at 200,000 cells per well in 6-well plates (SPL, cat. no. 30006) coated with Matrigel Growth Factor Reduced Basement Membrane Matrix (Corning, cat. no. 354230). On day 12, cells were centrifuged once more at 300 × *g* for 5 min and resuspended in 2 mL of fresh iMG differentiation medium with a three-cytokine cocktail. Fresh medium was added every other day through iMG day 25. On day 25, the cells were centrifuged at 300 × g for 2 min, resuspended in fresh medium containing the three-cytokine cocktail plus 100 ng/mL CD200 (Bon Opus Bio, cat. no. BP004) and 100 ng/mL CX3CL1 (PeproTech, cat. no. 300-31) and returned to the same plates. Medium was added every other day, and the cells were maintained until day 35.

### Co-culture of human cortical organoids and microglia

iMG were plated in confocal dishes at a density of 200,000 cells and left to stabilize for 3 days. At this time point, cortical organoids were transferred into ultra-low attachment 96-well U-bottom plates (Sigma-Aldrich, cat. no. CLS7007), and those assigned to the Aβ treatment group were treated with 2 µM Aβ for 24 h in this time point. Following treatment, the organoids were washed once with DPBS (Thermo Fisher Scientific, cat. no. 14190235) and placed onto the confocal dishes containing the stabilized iMG. Co-culture was initiated using cortical day 118 organoids and day 35 iMG. The co-cultures were maintained for 5 days in Neurobasal-A medium (Gibco, cat. no. 10888-022) containing 25 ng/mL GM-CSF (PeproTech, cat. no. 300-03) and 50 ng/mL TGF-β1 (PeproTech, cat. no. 100-21).

### Ultrasound system and LIPUS stimulation

LIPUS was applied to iMG-iCOs using a 5-MHz ultrasound transducer (V326-SU, Evident). The transducer was positioned using a three-axis linear motor stage (L-836, PI), and the focal depth was aligned using a pulser/receiver (DPR 500, JSR). Ultrasound signals were generated using a function generator (33600A, Keysight), amplified by an RF amplifier (325 LA, Electronics & Innovation), and delivered to the transducer. The acoustic characteristics of the transducer were evaluated using pulse-echo and hydrophone measurements, as previously described^[45]^.

Three LIPUS conditions were applied with different acoustic pressures and duty cycles: US1 (1 kPa, 40%), US2 (10 kPa, 20%), and US3 (100 kPa, 2%). The center frequency and pulse repetition frequency were fixed at 5 MHz and 1 kHz, respectively, for all conditions. LIPUS stimulation was initiated at the onset of co-culture and applied for 15 min every 24 h over five consecutive days. The Veh and Aβ groups were maintained without ultrasound stimulation.

### Preparation of single-cell suspensions and single-cell RNA sequencing (scRNA-seq) libraries from human iPSC-derived microglia–cortical organoid co-culture models (iMG-iCOs)

iMG-iCOs were dissociated following previously reported procedures^[46-48]^. For each condition, two iPSC-derived brain organoids and 400,000 iMG were used for single-cell dissociation. Organoids were cut into halves and washed three to four times with Hanks’ Balanced Salt Solution (HBSS; STEMCELL Technologies, cat. no. 37150) to remove remaining debris and culture medium.

iMG-iCOs were enzymatically dissociated using a papain-based solution (STEMCELL Technologies, cat. no. 07466). Each sample was incubated with 1 mL of prewarmed dissociation solution at 37 °C for 15 min on the orbital shaker. Samples were then gently triturated five to ten times with a wide-bore 1,000 μL pipette tip and incubated for a further 10 min under the same conditions. Additional trituration was performed with a standard P1000 pipette tip to further dissociate the tissue. Papain activity was quenched by adding ovomucoid protease inhibitor solution (Worthington, cat. no. LK003182). The resulting cell suspensions were passed through 40 μm filters and centrifuged.

Cells were fixed and permeabilized according to the manufacturer’s instructions using Evercode Fixation reagents (Parse Biosciences). The prepared samples were used to generate multiplexed scRNA-seq libraries with the Evercode™ Whole Transcriptome v3 split-pool combinatorial barcoding kit (Parse Biosciences, WT kit v3).

### scRNA-seq analysis of iMG-iCOs dataset

Gene Ontology (GO) enrichment analysis of DEGs was performed using GSEApy (v1.3.1) with gene sets from Enrichr’s GO_Biological_Process_2025 library. For protein–protein interaction (PPI) analysis, the top 300 DEGs were combined with the genes used for cell type annotation as partner genes, and the resulting gene list was submitted to the STRING database (https://string-db.org/). Cell trajectories analysis was performed using Scanpy (v1.10.3), and cell–cell interactions (CCIs) were inferred using LIANA (v1.5.0).

### Data quantification and statistical analysis

Raw FASTQ files were processed with the Trailmaker pipeline (Parse Biosciences). We performed quality control in the Trailmaker Insights module: we excluded cells with a mitochondrial transcript fraction above 5%, removed low-quality cells using a cubic spline-based filter on the gene-versus-transcript relationship, and identified and removed doublets with the scDblFinder algorithm. Counts were log-normalized, and the top 2,000 highly variable genes were selected using Scanpy (v1.10.3). To correct for batch effects, libraries were integrated with the Harmony algorithm. Dimensionality reduction was performed by PCA with 30 components, and cells were clustered using the Leiden algorithm at a resolution of 2.0. Differentially expressed genes (DEGs) were identified using the Wilcoxon rank-sum test implemented in the rank_genes_groups function of Scanpy. *P* values were adjusted using the Benjamini–Hochberg method.

### scRNA-seq analysis of publicly available iPSC-derived brain organoid-microglia assembloids (iBMAs) data

Publicly available iBMAs scRNA sequencing data (GSE220690) were used for analysis. Sequencing reads were mapped to the GRCh38 reference genome using Cell Ranger (v6.0.1). Cells were retained for downstream analysis if they expressed more than 200 genes and had a mitochondrial transcript fraction of no more than 1%. Doublets were identified and excluded using Scrublet (v0.2.3). Gene expression counts were normalized to counts per million (CPM) in Scanpy (v1.9.6), followed by regression of the mitochondrial transcript percentage. Batch effects across libraries were corrected through integration using scVI (v0.6.8). Differentially expressed genes were identified using the Wilcoxon rank-sum test.

### snRNA-seq analysis of publicly available human postmortem data

Human postmortem transcriptomic data (GSE237718) from three Aβ-positive cognitively normal (CN+) and three Aβ-positive individuals with Alzheimer’s disease dementia (ADD+) were selected all with Aβ plaque and the *APOE3/E4* genotype. The unfiltered count matrices were uploaded to Trailmaker (Parse Biosciences). Quality control and doublet removal were performed using the automated workflow provided by the Trailmaker platform (Parse Biosciences). Leiden clustering and UMAP visualization were performed by using Scanpy (v1.11.3). MiReg scores were calculated using the score_genes function provided by Scanpy.

## Acknowledgements

This research was supported by a grant of the Korea Dementia Research Project through the Korea Dementia Research Center (KDRC), funded by the Ministry of Health & Welfare and the Ministry of Science and ICT, Republic of Korea (RS-2024-00339665) for J.-C.P. This research was also supported by the SME Technology Innovation Development Program through the Korea Technology and Information Promotion Agency for SMEs (TIPA), funded by the Ministry of SMEs and Startups (MSS), Republic of Korea (RS-2025-25464326) for J.-C.P. This work was also supported by grants from the National Research Foundation of Korea (NRF) funded by the Korean government (MSIT) (RS-2026-25520892 for J.-C.P. and B. Park; RS-2026-25518922 for J.-C.P.). This work was also supported by the National Research Foundation of Korea (NRF) grant funded by the Korean government (MSIT) (No. RS-2024-00354315). This research was also supported by grants from the National Research Foundation of Korea (NRF), funded by the Ministry of Science and ICT (MSIT), Republic of Korea (RS-2026-25522080 and RS-2024-00462912) for B. Park. This research was also supported by a grant from the National Research Foundation of Korea (NRF), funded by the Ministry of Science and ICT (MSIT), Republic of Korea (RS-2026-25471691) for S.-E. Lee.

## Author Contributions

J.N., J.Y., R.K., B.P., S.-E.L., and J.-C.P. conceived and designed the study. J.N. performed the single-cell RNA sequencing data analysis, identified and characterized MiReg. J.N., M.-A.J., and R.K. conducted the computational and public dataset validation analyses. J.N. established and maintained the iPSC-derived microglia–cortical organoid co-culture models. J.N. and J.Y. performed the LIPUS experiments and contributed to sample preparation and data collection. J.N., R.K., and J.Y. prepared the figures and wrote the original manuscript. B.P., S.-E.L., and J.-C.P. supervised the study, provided scientific guidance, and revised the manuscript. All authors reviewed and approved the final manuscript.

## Data availability

scRNA-seq data from this study have been deposited in the GEO accession number GSE336051.

