## Supporting Information_Extended Data Fig1-5 for "A Unique Microglial State, Regulatory Microglia, in Human Brains and Brain Organoids in Alzheimer’s Disease"


**This file includes:**

Extended Data Fig.1 to 5

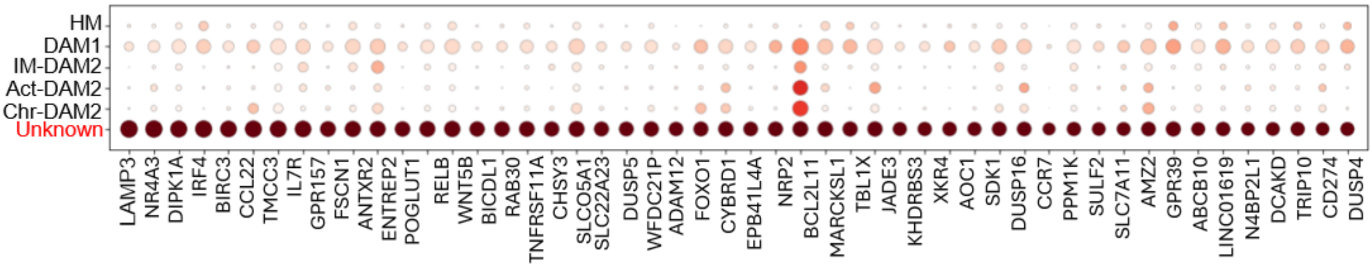


**Extended Data Fig.1. Top marker genes of Unknown cluster. a**. Dot plot of the top 50 genes upregulated in the Unknown cluster relative to all other microglial clusters (Wilcoxon rank-sum test; ranked by score; adjusted $p < 0.05$, log2 fold change $> 1$, expressed in $\geq 25\%$ of Unknown cells). Dot size indicates the fraction of cells expressing each gene; color indicates mean expression scaled from 0 to 1 per gene across clusters.

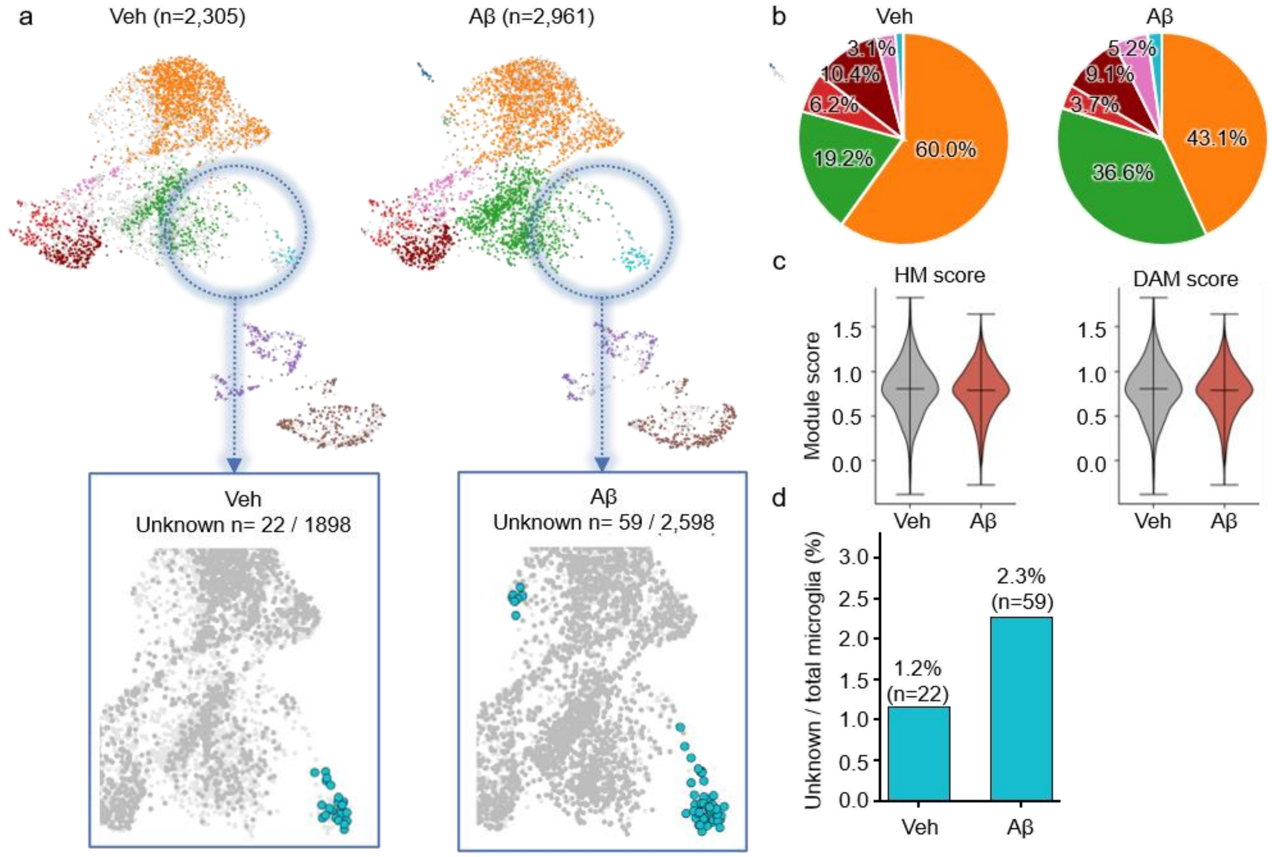


**Extended Data Fig.2. Microglial state composition and detection of an Unknown cluster in Veh and Aβ conditions.** **a.** UMAP of all cells split by condition (Veh, n = 2,305; Aβ, n = 2,961), colored by cluster annotation. Insets show magnified views of the region containing the Unknown cluster (Veh, n = 22 of 1,898 microglia; Aβ, n = 59 of 2,598 microglia). **b.** Proportions of microglial states among total microglia in Veh and Aβ conditions. **c.** Module scores for homeostatic microglia (HM) and disease-associated microglia (DAM) signatures in Veh and Aβ microglia. Horizontal lines indicate medians. **d.** Proportion of the Unknown cluster among total microglia in each condition. Numbers above bars indicate percentages and cell counts.

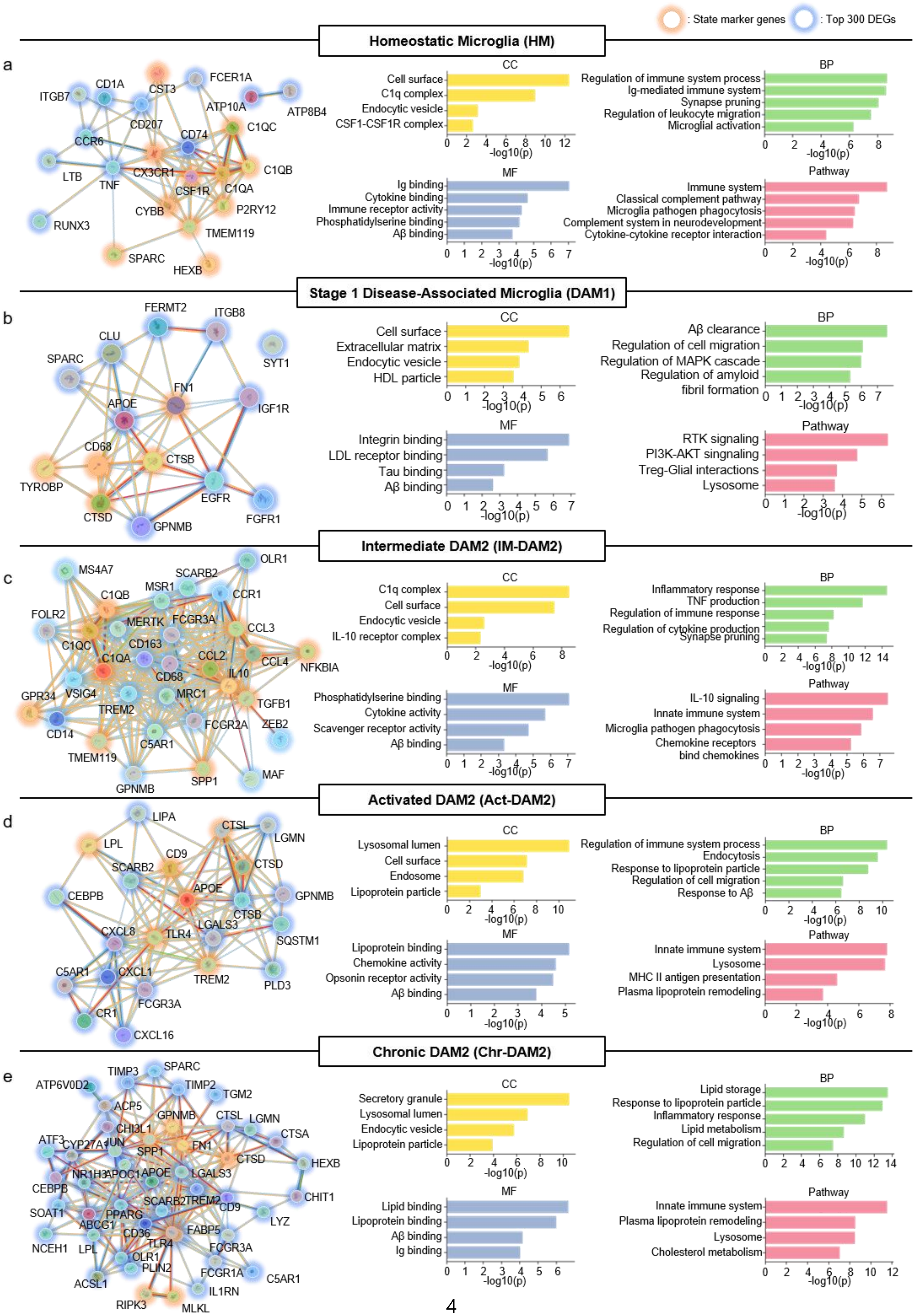

: State marker genes
: Top 300 DEGs
Homeostatic Microglia (HM)
a
ITGB7
CD1A
CST3
FCER1A
ATP10A
ATP8B4
CD207
CCR6
CD74
C1QC
LTB
TNF
CX3CR1
CSF1R
C1QA
C1QB
CYBB
P2RY12
RUNX3
TMEM119
SPARC
HEXB
CC
Cell surface
C1q complex
Endocytic vesicle
CSF1-CSF1R complex
0 2 4 6 8 10 12
-log10(p)
BP
Regulation of immune system process
Ig-mediated immune system
Synapse pruning
Regulation of leukocyte migration
Microglial activation
0 2 4 6 8
-log10(p)
MF
Ig binding
Cytokine binding
Immune receptor activity
Phosphatidylserine binding
Aβ binding
0 1 2 3 4 5 6 7
-log10(p)
Pathway
Immune system
Classical complement pathway
Microglia pathogen phagocytosis
Complement system in neurodevelopment
Cytokine-cytokine receptor interaction
0 2 4 6 8
-log10(p)
Stage 1 Disease-Associated Microglia (DAM1)
b
FERMT2
ITGB8
CLU
SYT1
SPARC
FN1
APOE
IGF1R
CD68
CTSB
TYROBP
EGFR
CTSD
FGFR1
GPNMB
CC
Cell surface
Extracellular matrix
Endocytic vesicle
HDL particle
0 1 2 3 4 5 6
-log10(p)
BP
Aβ clearance
Regulation of cell migration
Regulation of MAPK cascade
Regulation of amyloid fibril formation
0 1 2 3 4 5 6 7
-log10(p)
MF
Integrin binding
LDL receptor binding
Tau binding
Aβ binding
0 1 2 3 4 5 6 7
-log10(p)
Pathway
RTK signaling
PI3K-AKT singnaling
Treg-Glial interactions
Lysosome
0 1 2 3 4 5 6
-log10(p)
Intermediate DAM2 (IM-DAM2)
c
MS4A7
OLR1
SCARB2
MSR1
C1QB
CCR1
FOLR2
MERTK
FCGR3A
CCL3
C1QC
CD163
C1QA
CCL2
CCL4
NFKBIA
CD68
IL10
VSIG4
GPR34
MRC1
TREM2
TGFB1
CD14
FCGR2A
ZEB2
C5AR1
TMEM119
GPNMB
SPP1
MAF
CC
C1q complex
Cell surface
Endocytic vesicle
IL-10 receptor complex
0 2 4 6 8
-log10(p)
BP
Inflammatory response
TNF production
Regulation of immune response
Regulation of cytokine production
Synapse pruning
0 2 4 6 8 10 12 14
-log10(p)
MF
Phosphatidylserine binding
Cytokine activity
Scavenger receptor activity
Aβ binding
0 1 2 3 4 5 6 7
-log10(p)
Pathway
IL-10 signaling
Innate immune system
Microglia pathogen phagocytosis
Chemokine receptors bind chemokines
0 1 2 3 4 5 6 7
-log10(p)
Activated DAM2 (Act-DAM2)
d
LIPA
CTSL
LGMN
LPL
CD9
CTSD
SCARB2
APOE
CEBPB
GPNMB
CTSB
LGALS3
CXCL8
TLR4
SQSTM1
C5AR1
CXCL1
TREM2
PLD3
FCGR3A
CR1
CXCL16
CC
Lysosomal lumen
Cell surface
Endosome
Lipoprotein particle
0 2 4 6 8 10
-log10(p)
BP
Regulation of immune system process
Endocytosis
Response to lipoprotein particle
Regulation of cell migration
Response to Aβ
0 2 4 6 8 10
-log10(p)
MF
Lipoprotein binding
Chemokine activity
Opsonin receptor activity
Aβ binding
0 1 2 3 4 5
-log10(p)
Pathway
Innate immune system
Lysosome
MHC II antigen presentation
Plasma lipoprotein remodeling
0 2 4 6 8
-log10(p)
Chronic DAM2 (Chr-DAM2)
e
TIMP3
SPARC
ATP6V0D2
TIMP2
TGM2
ACP5
GPNMB
CTSL
LGMN
CHI3L1
CTSA
ATF3
CYP27A1
JUN
SPP1
FN1
CTSD
HEXB
NR1H3
APOC1
APOE
LGALS3
CEBPB
SCARB2
TREM2
CD9
CHIT1
SOAT1
PPARG
ABCG1
LYZ
CD36
FABP5
NCEH1
LPL
TLR4
FCGR3A
OLR1
PLIN2
FCGR1A
C5AR1
ACSL1
IL1RN
RIPK3
MLKL
CC
Secretory granule
Lysosomal lumen
Endocytic vesicle
Lipoprotein particle
0 2 4 6 8 10
-log10(p)
BP
Lipid storage
Response to lipoprotein particle
Inflammatory response
Lipid metabolism
Regulation of cell migration
0 2 4 6 8 10 12 14
-log10(p)
MF
Lipid binding
Lipoprotein binding
Aβ binding
Ig binding
0 1 2 3 4 5 6
-log10(p)
Pathway
Innate immune system
Plasma lipoprotein remodeling
Lysosome
Cholesterol metabolism
0 2 4 6 8 10 12
-log10(p)

**Extended Data Fig.3. Microglial states are defined by distinct molecular networks and functional programs. a–e.** PPI networks (left) and selected GO/pathway enrichment (right) of **(a)** HM, **(b)** DAM1, **(c)** IM-DAM2, **(d)** Act-DAM2, and **(e)** Chr-DAM2. Networks were constructed using STRING v_12.5 from state marker genes (orange) and genes from the top 300 DEGs of each state vs. all other states; Wilcoxon rank-sum test, filtered to retain only those interacting with at least one marker gene (blue). Edge colors indicate STRING interaction evidence types. GO (CC, MF, BP) and pathway enrichment was performed on network genes / top 300 DEGs using ToppGene Suite (ToppFun). Bars indicate $-\log_{10}(p)$.

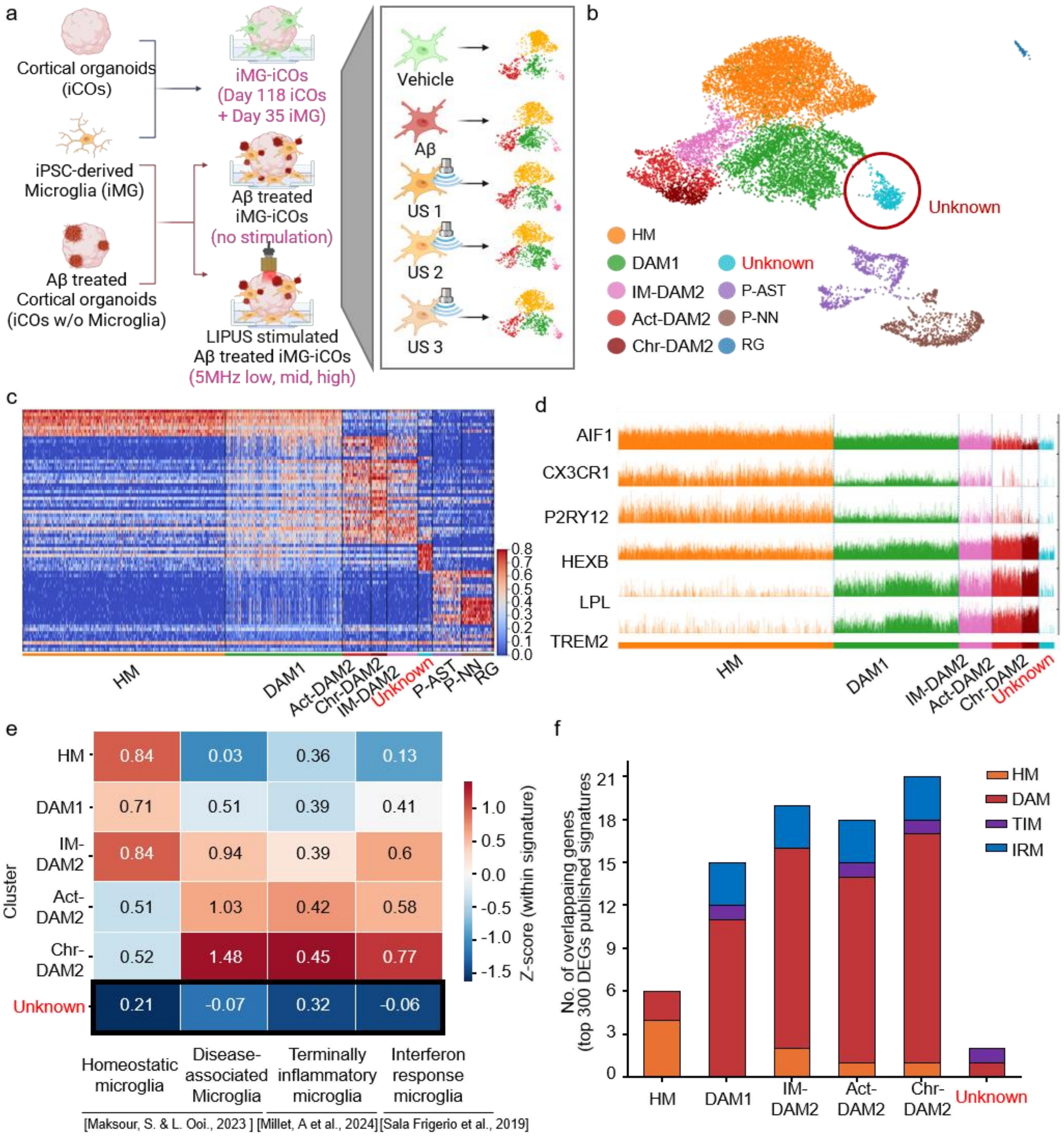


**Extended Data Fig.4. Annotation of microglial states and comparison of the Unknown cluster with published microglial signatures across all conditions. a.** Overall experimental design of this study. Human iPSC-derived cortical organoids (iCOs; day 118) were co-cultured with iPSC-derived microglia (iMGs; day 35) to generate microglia–cortical organoid co-culture models (iMG-iCOs). The iMG-iCOs were divided into five experimental groups: vehicle (Veh), Aβ, and Aβ with three different intensities of low-intensity pulsed ultrasound (LIPUS; US1, US2, and US3). Following five days of co-culture, cells were collected for single-cell RNA sequencing (scRNA-seq). **b.** UMAP of profiled cells ($n = 12,546$) colored by cluster annotation: homeostatic microglia (HM), stage 1 disease-associated microglia (DAM1), intermediate DAM stage 2 (IM-DAM2), activated DAM2 (Act-DAM2), chronic DAM2 (Chr-DAM2), mature/pre-mature astrocytes (P-AST), pre-mature neurons/neurons (P-NN) and proliferating/radial glia (RG). The circled cluster, which could not be assigned to any previously characterized microglial state, was labelled Unknown. **c.** Heatmap of the top 8 marker genes for each cluster. Color represents scaled expression (0–1 per gene). **d.** Tracks plots of canonical microglial genes (*AIF1, CX3CR1, P2RY12, HEXB, LPL, TREM2*). **e.** Heatmap of signature scores for published microglial states across clusters. The reference signatures include Homeostatic Microglia (HM) and

Disease-associated Microglia (DAM) (Maksour, S. and L. Ooi, 2023), Terminally Inflammatory Microglia (TIM) (Millet et al., 2024), and Interferon Response Microglia (IRM) (Sala Frigerio et al., 2019). Scores are shown as z-scores normalized within each signature. **f.** Stacked bar chart exhibits the number of genes shared between the top 300 DEGs of each cluster and each published signature: Homeostatic Microglia (HM) and Disease-associated Microglia (DAM) (Maksour, S. and L. Ooi, 2023), Terminally Inflammatory Microglia (TIM) (Millet et al., 2024), and Interferon Response Microglia (IRM) (Sala Frigerio et al., 2019).

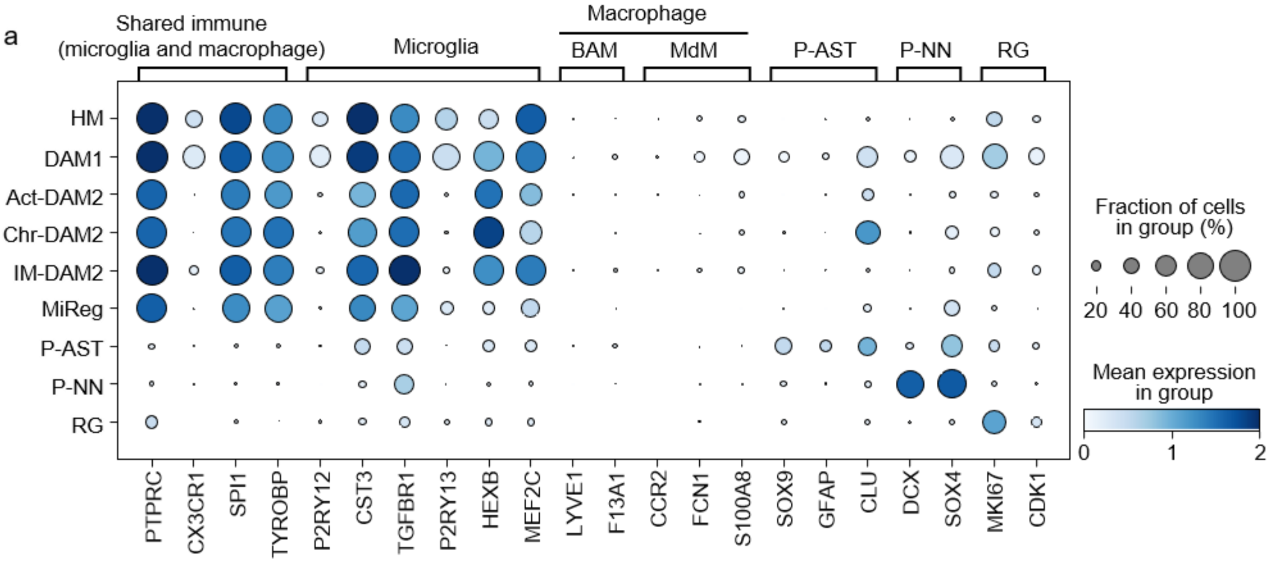


**Extended Data Fig.5. Microglial states retain microglial identity with minimal expression of macrophage markers. a.** Dot plot showing the expression of shared immune markers (*PTPRC, CX3CR1, SPI1, TYROBP*), microglial markers (*P2RY12, CST3, TGFBR1, P2RY13, HEXB, MEF2C*), border-associated macrophage (BAM) markers (*LYVE1, F13A1*), and monocyte-derived macrophage (MdM) markers (*CCR2, FCN1, S100A8*) across six microglial states (HM, DAM1, Act-DAM2, Chr-DAM2, IM-DAM2, MiReg). Markers of non-microglial populations, including P-AST (*SOX9, GFAP, CLU*), P-NN (*DCX, SOX4*), and RG (*MKI67, CDK1*), are also shown. Dot size indicates the percentage of cells expressing each gene, and color indicates mean log-normalized expression (no per-gene scaling; range, 0–2).
